# Biocompatible secondary metabolites from the endophytic fungus *Alternaria alstroemeriae* promote *in vitro* rhizogenesis without tissue browning in *Oryza sativa* L

**DOI:** 10.64898/2026.12.20.775666

**Authors:** Aabha Sujit Humnabadkar, Bhavana Shruti Doddi, Janani Abirami Sriram, Beena DB

**Affiliations:** Indian Institute of Science Education and Research Pune, Pune, Maharashtra, India; Tata Institute of Fundamental Research, Mumbai, India

**Keywords:** Plant tissue culture, *In vitro* rhizogenesis, Endophytic fungi, Biocompatible fungal metabolites, *Alternaria alstroemeriae*, *Oryza sativa*

## Abstract

Plant tissue culture relies heavily on synthetic plant growth regulators to direct *in vitro* organogenesis; however, synthetic auxins incur high costs and frequently trigger tissue browning or supra-optimal root inhibition. Although saprophytic fungi also synthesize auxins, their organic extracts often contain thermostable phytotoxins that induce oxidative stress and explant necrosis under axenic conditions. In contrast, endophytic fungi coevolve to reside asymptomatically within living host tissues, producing biocompatible phytohormone–metabolite complexes suited for micropropagation. Here, the endophytic fungal isolate *Alternaria alstroemeriae* (isolate LP3SS1), obtained from *Lantana camara*, was evaluated for indole-3-acetic acid (IAA) biosynthesis and *in vitro* rooting efficacy in rice (*Oryza sativa* L. cv. IR64). Submerged fermentation yielded a maximum spectrophotometric indole concentration of 0.1617 mg/mL at 2 mg/mL L-tryptophan supplementation before declining at higher doses. Authentic IAA and co-eluting metabolites were confirmed via Salkowski’s assay, thin-layer chromatography (*Rf* = 0.815), Fourier-transform infrared spectroscopy, and high-performance liquid chromatography (quantifying 0.16945 mg/mL specific IAA). Column chromatography yielded a partially purified fraction (Fraction 4) with 2.3-fold indole enrichment (0.3708 mg/mL). When added to half-strength Murashige and Skoog medium at 0.5 mg/L total indole equivalents, the unfractionated crude extract significantly outperformed synthetic IAA and Fraction 4 in promoting *in vitro* rhizogenesis (2.5 cm root length; 17.9 roots/clump) while preventing synthetic IAA-induced leaf browning. These findings demonstrate that host-compatible endophytic metabolites act as synergistic, purification-free bio stimulants for *in vitro* plant propagation.

## Introduction

Plant tissue culture and micropropagation are indispensable platforms for rapid clonal multiplication, germplasm conservation, and crop improvement. Successful *in vitro* regeneration, particularly adventitious root induction (rhizogenesis) depends critically on the exogenous supply of auxins such as indole-3-acetic acid (IAA), indole-3-butyric acid (IBA), and α-naphthaleneacetic acid (NAA) (Casimiro et al. 2001; Bunsangiam et al. 2021). Despite their widespread usage, reliance on commercial synthetic plant growth regulators (PGRs) inflates the operational cost of large-scale micropropagation and frequently induces physiological disorders in cultured explants, including hyperhydricity, tissue browning, and supra-optimal inhibition of root elongation (Ivanchenko et al. 2010). Consequently, identifying naturally derived, biocompatible organic supplements and microbial metabolites that can replace synthetic auxins in *in vitro* culture media has become a major priority in plant biotechnology (Nair and Padmavathy 2014; Bayubaskara et al. 2023; Bharucha et al. 2013).

While a broad spectrum of soil and saprophytic fungi are capable of synthesizing IAA, their ecological lifestyle makes them poorly suited as direct sources of crude tissue culture supplements. Free-living saprophytes and necrotrophs frequently synthesize low-molecular weight, thermostable phytotoxins such as quinones, organic acids, and perylenequinones which are designed to disrupt host cell membranes (Agudo-Jurado et al. 2023). When co-extracted into organic solvents and incorporated into sterile micropropagation media, these secondary metabolites trigger oxidative stress, polyphenol oxidase-mediated browning, and explant necrosis (Permadi et al. 2023). In contrast, endophytic fungi coevolve to reside asymptomatically within living internal plant tissues, engaging in finely tuned biochemical crosstalk with their hosts (Nair and Padmavathy 2014; Jahn et al. 2021). Rather than producing destructive virulence factors, endophytes synthesize canonical phytohormones alongside non-phytotoxic secondary metabolites and antioxidants that modulate host cell division, root architecture, and stress resilience without inducing tissue damage (Contreras-Cornejo et al. 2009; Naureen et al. 2022; Singh and Kumar 2023).

Bioprospecting endophytes from hardy, fast-growing, stress-tolerant hosts such as *Lantana camara* offers distinct biotechnological advantages and such isolates maintain robust secondary metabolism on inexpensive media and secrete balanced metabolite cocktails that mimic endogenous plant signaling (Khalil et al. 2021; Airin et al. 2023). Although numerous studies have reported that endophytic fungi synthesize IAA via L-tryptophan-dependent pathways and promote growth in soil or greenhouse trials (Chutima and Lumyong 2012; Numponsak et al. 2018; Jagannath et al. 2019), non-sterile soil environments introduce confounding microbial and edaphic variables that obscure direct morphogenic mechanisms (Frankenberger and Brunner 1983). *In vitro* plant tissue culture systems in sterile conditions eliminate these variables, enabling precise quantification of how endophytic metabolites regulate explant organogenesis. Furthermore, while previous studies have evaluated crude microbial extracts primarily on germinating seedlings or whole plants (Myo et al. 2019; Khalil et al. 2021), direct comparisons of unfractionated crude endophytic extracts, column-purified fungal IAA, and synthetic IAA at standardized indole equivalents have not yet been reported in *in vitro* plant tissue culture systems.

In the present study, we characterized L-tryptophan-dependent indole biosynthesis in the endophytic fungus *Alternaria alstroemeriae*, isolated from *Lantana camara*, using chromatographic and spectroscopic methods. To test whether host-compatible endophytic secondary metabolites outperform isolated auxins during micropropagation, we evaluated *in vitro* rooting and shoot growth in clonally propagated rice (*Oryza sativa* L. cv. IR64) treated with crude fungal extract, partially purified fungal IAA, and synthetic IAA at matched indole doses.

## Materials and Methods

The endophytic fungal isolate *Alternaria alstroemeriae* (isolate LP3SS1), previously isolated in our laboratory from surface-sterilized stem tissues of *Lantana camara* and identified via internal transcribed spacer (ITS) rDNA sequencing and maintained as a glycerol stock at −40 °C. Prior to fermentation experiments, agar plugs containing fungal mycelia were aseptically transferred onto Potato Dextrose Agar (PDA; HiMedia®, GM096) plates and incubated at room temperature (25 ± 2 °C) for 4 days. Cultures were revived through successive subcultures on fresh PDA plates to verify viability and morphological uniformity prior to inoculum preparation.

### 2. Optimization of indole production and metabolite extraction

#### 2.1 Submerged fermentation with L-tryptophan supplementation

To determine the optimal precursor concentration for indole biosynthesis, mycelial agar plugs (4 cm × 4 cm) from actively growing PDA cultures were inoculated into conical flasks containing 800 mL of sterile Potato Dextrose Broth (PDB; HiMedia®, TM331). Media were supplemented with filter-sterilized L-tryptophan at final concentrations of 2, 4, and 6 mg/mL, while PDB without L-tryptophan served as the control. Following preliminary trials comparing static and agitated conditions, all flasks were incubated at 27 °C for 30 days on an orbital shaker at 120 rpm to ensure uniform aeration and biomass dispersion.

#### 2.2 Extraction of intra and extracellular fungal metabolites

After 30 days of incubation, methanol equivalent to 10% (v/v) of the culture volume was added to each flask, mixed thoroughly, and allowed to stand at room temperature for 15 min. The culture broth was filtered through Whatman No. 1 filter paper to separate the mycelial biomass from the culture filtrate containing extracellular metabolites. Fresh mycelial weight was recorded, after which the biomass was macerated in a mortar and pestle with 10 mL of methanol and filtered to recover intracellular metabolites.

The extracellular filtrate and intracellular methanolic extract were pooled and concentrated in a hot-air oven at 60 °C for 2–3 h to reduce the aqueous volume. The concentrated aqueous phase was subjected to liquid–liquid partitioning in a separatory funnel using an equal volume (1:1, v/v) of ethyl acetate (EtOAc). The upper organic phase was collected and the aqueous phase was re-extracted twice with fresh ethyl acetate. Pooled organic fractions were evaporated to dryness at 60 °C to obtain the crude metabolite extract. The dried extract was weighed, dissolved in methanol to a stock concentration of 5 mg/mL, and stored at 4 °C.

### 3. Qualitative and quantitative characterization of fungal IAA

#### 3.1 Spectrophotometric quantification (Salkowski’s assay)

Indole compound production was quantified colorimetrically using Salkowski’s reagent, freshly prepared by mixing 24.5 mL of 70% perchloric acid, 24.5 mL of distilled water, and 1 mL of 0.5 M ferric chloride (FeCl^3^) (Meudt and Gaines 1967). A calibration curve was generated using analytical grade IAA standards (0.010–0.100 mg/mL in methanol) by mixing 1.6 mL of standard solution with 0.4 mL of Salkowski’s reagent (2 mL total volume), incubating in the dark for 24 h, and measuring absorbance at 517 nm on a UV–Visible spectrophotometer (Genesis 10S, Thermo Scientific).

To prevent solution turbidity during analysis, crude fungal extracts (5 mg/mL) were diluted to 0.1 mg/mL in methanol and mixed with Salkowski’s reagent at a 1:2 (v/v) ratio. Following dark incubation for 24 h, absorbance was recorded at 517 nm. The treatment yielding the highest indole concentration (2 mg/mL L-tryptophan) was selected for chromatographic purification and *in vitro* plant bioassays. For tissue culture bioassays, the methanolic crude extract was evaporated to dryness under reduced pressure at 40 °C using a rotary evaporator, redissolved in sterile distilled water to 0.5 mg/mL, and stored at 4 °C.

#### 3.2 Thin-layer chromatography (TLC)

Glass TLC plates (75 × 25 × 1.4 mm) were coated with a slurry of silica gel-G (HiMedia®, GRM7480; 1 g in 2.5 mL distilled water), air-dried for 30 min, and activated at 90 °C for 24 h. Multiple mobile phases were screened to optimize resolution, including neat hexane, ethyl acetate, and methanol, as well as combined mixtures of hexane:ethyl acetate (1:4, 1:3, and 1:2, v/v) and methanol:ethyl acetate (1:19, 1:9, and 1:4, v/v). Aliquots of crude fungal extract and authentic IAA standard were spotted onto activated plates using capillary tubes and developed in a covered chamber containing 5 mL of the optimal mobile phase, methanol:ethyl acetate (1:4, v/v), until the solvent front migrated three-quarters of the plate length. Air-dried plates were sprayed with Salkowski’s reagent to visualize pink-to-brown indole spots (Ehmann 1977), and retention factor (*Rf*) values were calculated as the ratio of solute migration distance to solvent front distance.

#### 3.4 Partial purification via silica gel column chromatography

The crude extract from the 2 mg/mL L-tryptophan culture was fractionated on a borosilicate glass column (300 × 18 mm) wet-packed to three-quarters height with silica gel (Qualigens, CAS No. 7631-86-9) in methanol:ethyl acetate (1:4, v/v). Following sample loading, the column was eluted isocratically with methanol:ethyl acetate (1:4, v/v), and 11 mL fractions were collected at 5 min intervals. Each fraction was screened with Salkowski’s reagent and quantified spectrophotometrically at 517 nm. The fraction exhibiting the highest indole enrichment (Fraction 4) was concentrated to dryness via rotary evaporation at 40 °C (Rotavapor® R-100) and reconstituted in distilled water to 0.5 mg/mL for FTIR analysis and *in vitro* rooting assays.

#### 3.4 Fourier-transform infrared spectroscopy (FTIR)

Functional group profiles of the partially purified fungal fraction and standard IAA were compared using a Nicolet Summit X FTIR spectrometer (Thermo Scientific). After cleaning the sample holder with isopropanol, 5 μL of each sample was loaded and air-dried. Transmission spectra were acquired across wavenumber 400– 4000 cm^−1^ and processed using OMNIC Paradigm software.

#### 3.5 High-performance liquid chromatography (HPLC)

Specific quantification of IAA in the crude extract (2 mg/mL L-tryptophan treatment) was conducted at Robust Material Technologies Pvt. Ltd., Bengaluru, India. Analysis was performed using an Agilent 1260 HPLC system equipped with a reverse-phase C18 column (4.6 mm × 250 mm, 5 μm particle size) and a UV detector set at 280 nm (Frankenberger and Brunner 1983; Sharma et al. 2014). Crude extract (0.5 mL) was diluted to 1.0 mL with methanol, and 20 μL was injected alongside an authentic IAA standard (0.1 mg/mL in methanol). Isocratic elution was performed using 0.1% aqueous acetic acid and methanol (75:25, v/v) at a flow rate of 1.0 mL/min. IAA was identified by retention time matching and quantified from integrated peak areas relative to the external standard.

### 4. *In vitro* propagation and rhizogenesis bioassay in *Oryza sativa*

#### 4.1 Explant preparation and shoot multiplication

Mature seeds of paddy (*Oryza sativa* L. cv. IR64), obtained from the Zonal Agricultural Research Station, Mandya, Karnataka, were dehusked and surface-sterilized sequentially with Tween 80 (5 min), 0.5% Bavistin (5 min), 70% ethanol (30 s), and 0.05% mercuric chloride (HgCl^2^; 5 min), with 4–5 rinses in sterile distilled water after each step. Sterilized seeds were germinated on hormone-free Murashige and Skoog (MS) medium (HiMedia®, PT012-10X1L) containing 30 g/L sucrose and 0.8% agar (pH 5.8, autoclaved at 121 °C and 15 psi for 20 min). Resulting seedlings were transferred to liquid MS medium supplemented with 30 g/L sucrose, 0.1 mg/L NAA, and 1.0 mg/L 6-benzylaminopurine (BAP) for clonal shoot proliferation. All cultures were maintained at 24 ± 2 °C under a 12 h photoperiod provided by cool-white fluorescent lamps.

#### 4.2 *In vitro* rooting treatments

Prior to rooting assays, multiplied shoot clumps were subcultured onto hormone-free MS medium for 7 days to deplete endogenous residual PGRs. Uniform clumps (3–4 shoot propagules/clump) were then transferred onto half-strength MS medium (30 g/L sucrose, 0.8% agar) across four treatments: (i) hormone-free control, (ii) crude fungal extract, (iii) partially purified fungal IAA fraction (Fraction 4), and (iv) analytical grade synthetic IAA. Based on preliminary dose-optimization trials evaluating multiple synthetic IAA concentrations (data not shown), 0.5 mg/L was selected as the standard benchmark dose for comparing rhizogenic efficacy across treatments. To ensure direct physiological comparison, additions of crude extract and partially purified fraction were normalized to deliver 0.5 mg/L total indole equivalents (based on Salkowski spectrophotometric quantification), matching the 0.5 mg/L concentration of synthetic IAA, and incorporated into the medium prior to autoclaving at 121 °C (15 psi, 20 min). Each treatment consisted of three independent replicates, with three culture bottles per replicate and three shoot clumps per bottle (*n* = 27 clumps/treatment). After 45 days of incubation (24 ± 2 °C, 12 h photoperiod), average root length (cm), root number per clump, shoot length (cm), shoot number per clump, and visual morphological quality were recorded.

### 5. Statistical analysis

All experiments were performed in triplicate, and data are expressed as mean ± standard deviation. Treatment differences for fungal indole production and *in vitro* plant growth parameters were evaluated using one-way analysis of variance (ANOVA), followed by Fisher’s Least Significant Difference (LSD) post-hoc test at a significance threshold of *p* < 0.05.

## Results and Discussion

### 1. Growth morphology and L-tryptophan dependent indole biosynthesis

In preliminary trials, *A. alstroemeriae* exhibited distinct growth morphologies depending on agitation. Static incubation produced a dense surface mycelial mat, whereas orbital shaking at 120 rpm generated uniform, bead-like mycelial pellets that facilitated nutrient mass transfer and metabolite secretion. Consequently, submerged agitated culture was selected for metabolite production.

Supplementation of PDB with L-tryptophan significantly altered both fungal biomass accumulation and indole biosynthesis (*p* = 0.001; **Table 1**). Fresh mycelial biomass was highest in the tryptophan-free control (118.28 g) and declined progressively with increasing L-tryptophan levels, dropping to 67.91 g at 2 mg/mL and 29.33 g at 6 mg/mL. This inverse relationship indicates that elevated exogenous tryptophan imposes metabolic feedback or osmotic stress that restricts vegetative hyphal proliferation while redirecting carbon flux toward secondary metabolism (Kumla et al. 2013; Numponsak et al. 2018).

**Table 1.**
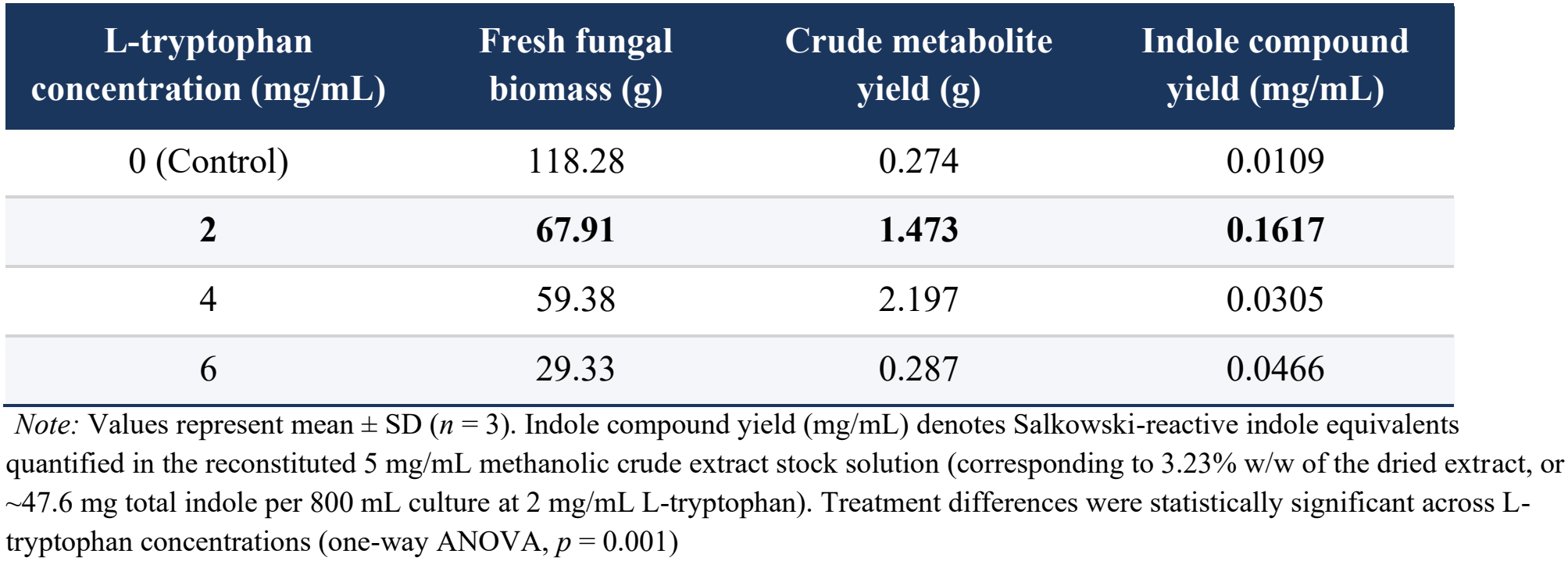
Effect of L-tryptophan concentration on fresh fungal biomass, crude ethyl acetate extract yield, and spectrophotometric indole compound yield in *Alternaria alstroemeriae* after 30 days of submerged cultivation.

Upon reaction with Salkowski’s reagent, extracts from L-tryptophan-supplemented cultures developed a pronounced pink-to-brown coloration indicative of indole derivatives, whereas unsupplemented control extracts showed only a faint color shift. Spectrophotometric quantification confirmed that indole production peaked at 2 mg/mL L-tryptophan (0.1617 mg/mL), representing a nearly 15-fold increase over the basal tryptophan-free culture (0.0109 mg/mL; Table 1). Further increasing L-tryptophan to 4 and 6 mg/mL reduced indole yields to 0.0305 and 0.0466 mg/mL, respectively, despite maximum total crude extract mass (2.197 g) occurring at 4 mg/mL. Thus, 2 mg/mL L-tryptophan represents the physiological optimum for channeling precursor flux into auxin biosynthesis in *A. alstroemeriae* without triggering substrate inhibition (Napitupulu et al. 2019; Khianngam et al. 2023). Notably, repeated subculturing of *A. alstroemeriae* on PDA did not diminish its indole-producing capacity, demonstrating stable biosynthetic potential without strain attenuation during routine laboratory maintenance.

### 2. Chromatographic separation and spectroscopic confirmation of IAA

Because Salkowski’s reagent reacts broadly with indole-3-pyruvic acid, indole-3-acetamide, and related indolic intermediates (Ehmann 1977; Gilbert et al. 2018), chromatographic and spectroscopic analyses were performed to verify authentic IAA production. Among the TLC solvent systems evaluated, methanol:ethyl acetate (1:4, v/v) provided optimal spot resolution. The crude fungal extract produced a distinct Salkowski-positive band at *Rf* = 0.815, closely matching standard IAA (*Rf* = 0.808 Fig. 1), alongside additional lower mobility bands corresponding to co-extracted fungal metabolites.

**Fig. 1.**
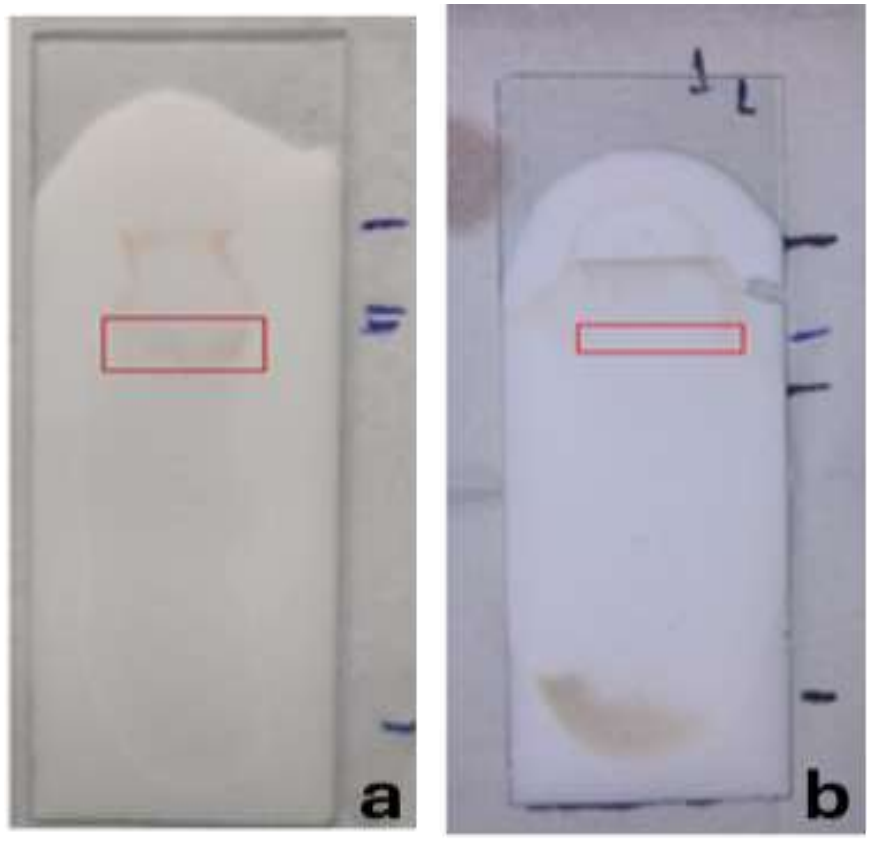
Thin-layer chromatography (TLC) separation of indole compounds developed in methanol:ethyl acetate (1:4, v/v) and visualized with Salkowski’s reagent: **a:** authentic IAA standard (*Rf* = 0.808); **b:** *A. alstroemeriae* crude extract (*Rf* = 0.815).

Silica gel column chromatography using methanol:ethyl acetate (1:4, v/v) successfully partitioned the crude extract, with Salkowski-reactive indoles eluting across fractions 3, 4, and 5 (Fig. 2). Fraction 4 exhibited the highest indole concentration (0.3708 mg/mL), representing a 2.3-fold enrichment over the unfractionated crude extract (0.1617 mg/mL). Because indole reactivity spanned three consecutive fractions, Fraction 4 was designated as partially purified fungal IAA (Giri et al. 2020).

**Fig. 2.**
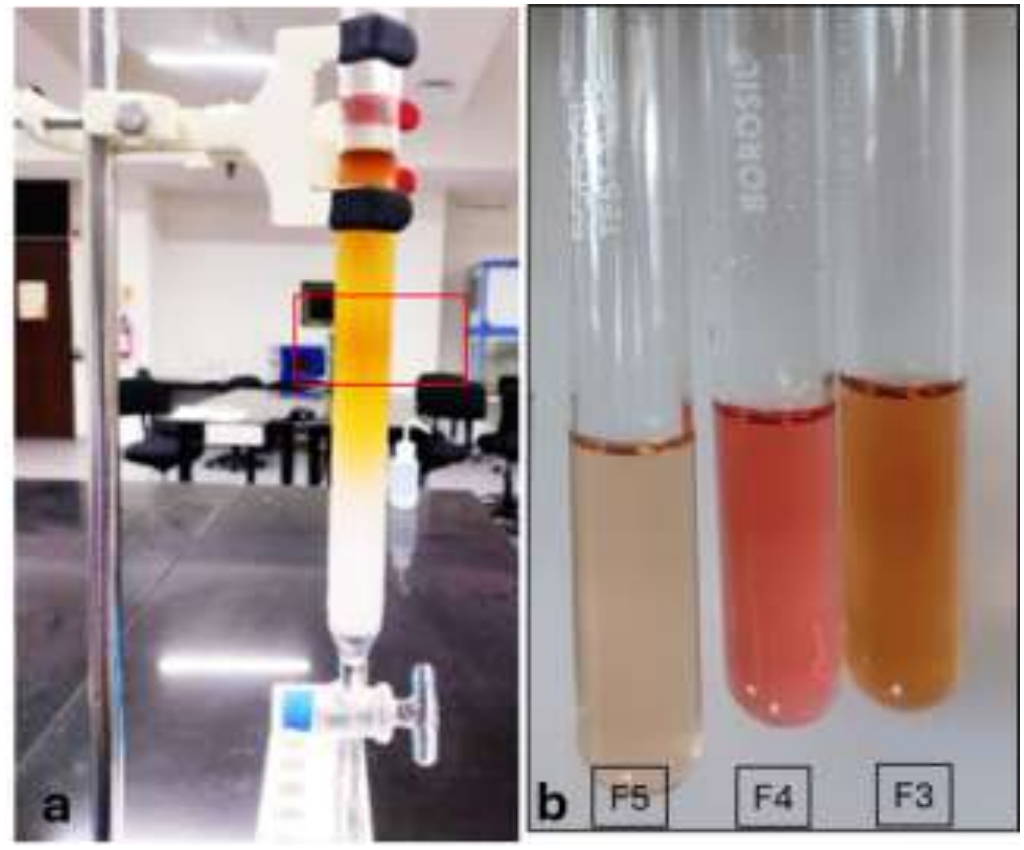
Partial purification of fungal IAA via silica gel column chromatography: **a:** elution profile showing the indole-enriched band (red box); **b:** Salkowski’s colorimetric reaction across eluted fractions F3, F4, and F5, showing peak enrichment in F4.

FTIR spectroscopy of Fraction 4 revealed key functional group vibrations matching those of standard IAA (Fig. 3). A broad absorption band across 3300–3500 cm^−1^ corresponding to indolic N–H and carboxylic O–H stretching, a sharp carbonyl (C=O) stretching peak at 1600–1700 cm^−1^ and aromatic ring bending vibrations in the 500–1000 cm^−1^ fingerprint region (Buensateai et al. 2012; Marappa et al. 2020).

**Fig. 3.**
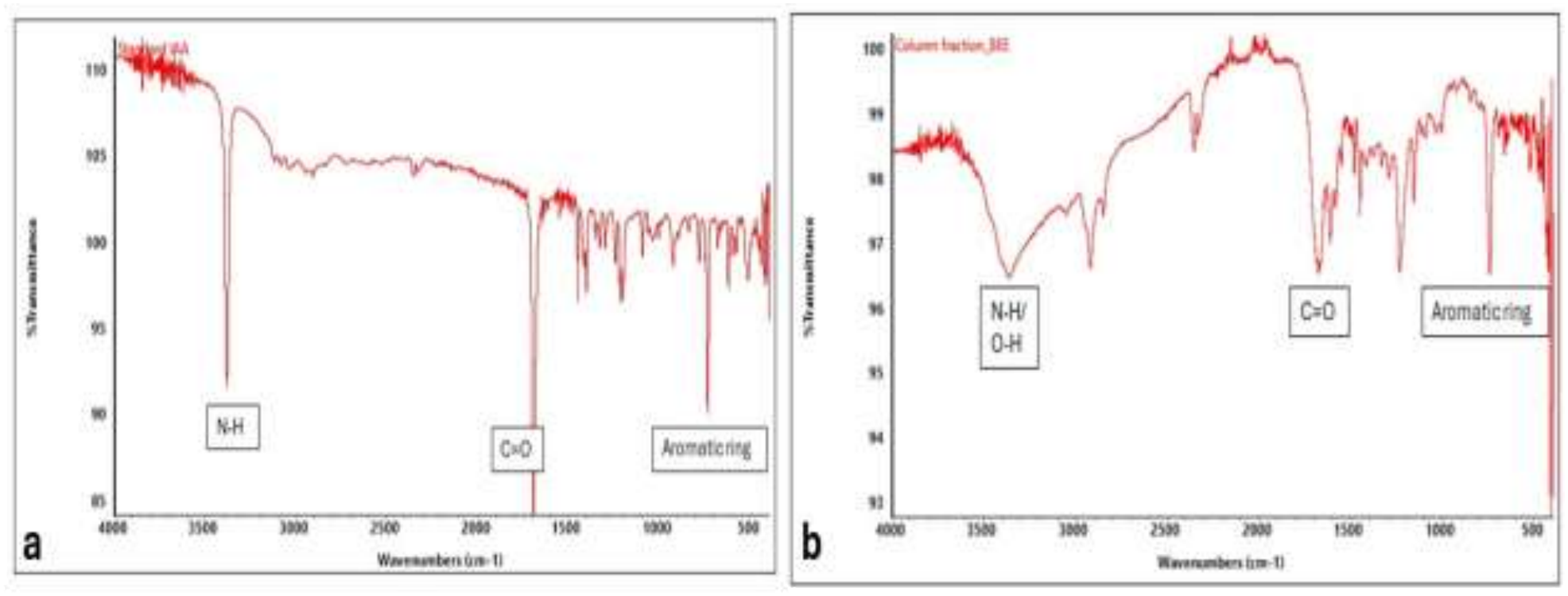
Comparative Fourier-transform infrared (FTIR) transmission spectra (400–4000 cm^−1^) of **a**: IAA standard and **b:** partially purified fungal IAA (column fraction F4), highlighting matching N–H/O–H (3300– 3500 cm^−1^), C=O (1600–1700 cm^−1^), and aromatic ring (500–1000 cm^−1^) absorption bands.

Reverse-phase HPLC analysis further confirmed the presence of authentic IAA in the crude extract, resolving a sharp peak at a retention time of 12.496 min that corresponded closely with the standard IAA peak at 12.273 min (Fig. 4). Peak area quantification established a specific IAA concentration of 0.16945 mg/mL (169.45 ppm), aligning closely with the spectrophotometric indole estimate (0.1617 mg/mL) and comparable to IAA yields reported in other endophytic fungi (Numponsak et al. 2018; Jagannath et al. 2019). Importantly, the crude extract chromatogram also displayed prominent early-eluting polar peaks (3.0–6.0 min) and a major late-eluting hydrophobic peak (∼19.5 min; Fig. 4b), confirming that the crude preparation contains a complex repertoire of non-IAA fungal secondary metabolites that could contribute to the bioactivity of the unfractionated extract.

**Fig. 4.**
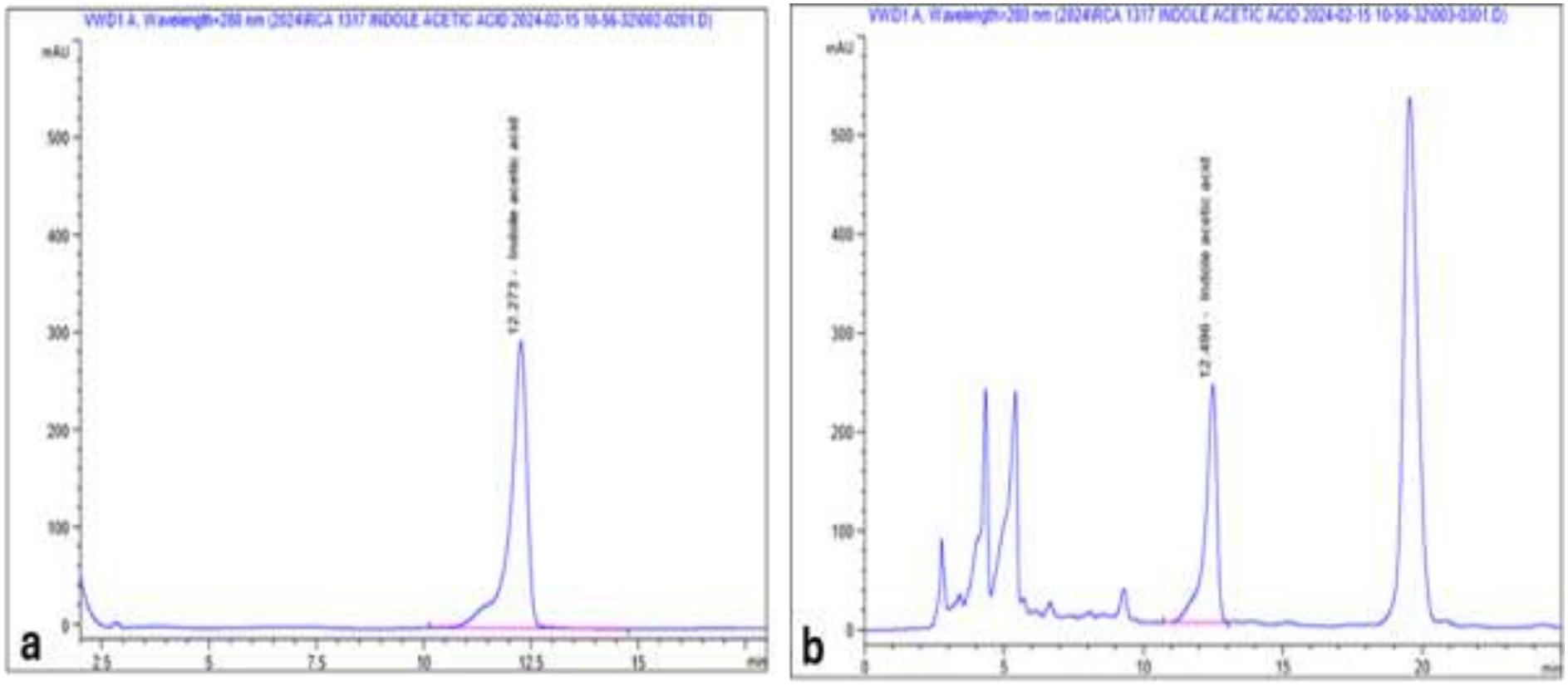
Reverse-phase HPLC chromatograms (280 nm) of **a**: IAA standard (retention time 12.273 min) and **b:** *A. alstroemeriae* crude extract showing the matching IAA peak (12.496 min) alongside co-extracted polar (3– 6 min) and non-polar (∼19.5 min) fungal metabolites.

### 3. *In vitro* rhizogenesis and explant vigor with endophytic metabolites

To evaluate the practical utility of fungal metabolites as PGR substitutes in plant tissue culture, *O. sativa* shoots were cultured on half-strength MS medium normalized to 0.5 mg/L total indole equivalents across treatments. Significant treatment effects were observed for mean root length (*p* = 7.915 × 10^−6^), root number (*p* = 0.0288), and shoot number (*p* = 0.0120), whereas shoot length remained statistically invariant across treatments (*p* = 0.25; Figs. 5 and 6). Crucially, the crude fungal extract promoted the strongest rhizogenic response across all treatments, producing the highest mean root length (2.5 cm) and root number (17.9 roots/clump), followed by the hormone-free control (2.1 cm and 16.28 roots/clump), partially purified fungal IAA (1.9 cm and 11.04 roots/clump), and synthetic IAA (1.5 cm and 14.17 roots/clump).

**Fig. 5.**
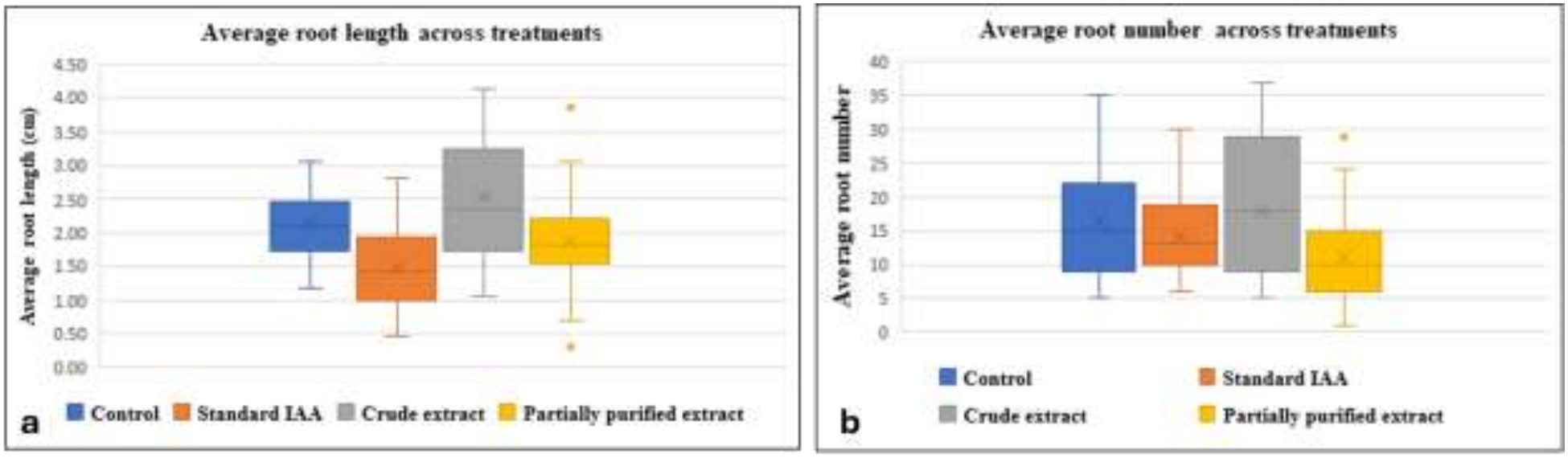
Effect of hormone-free control, synthetic IAA, crude fungal extract, and partially purified fungal extract (0.5 mg/L indole equivalents) on **a**: mean root length (cm) and **b**: mean root number of *Oryza sativa* L. cv. IR64 after 45 days on half-strength MS medium.

**Fig. 6.**
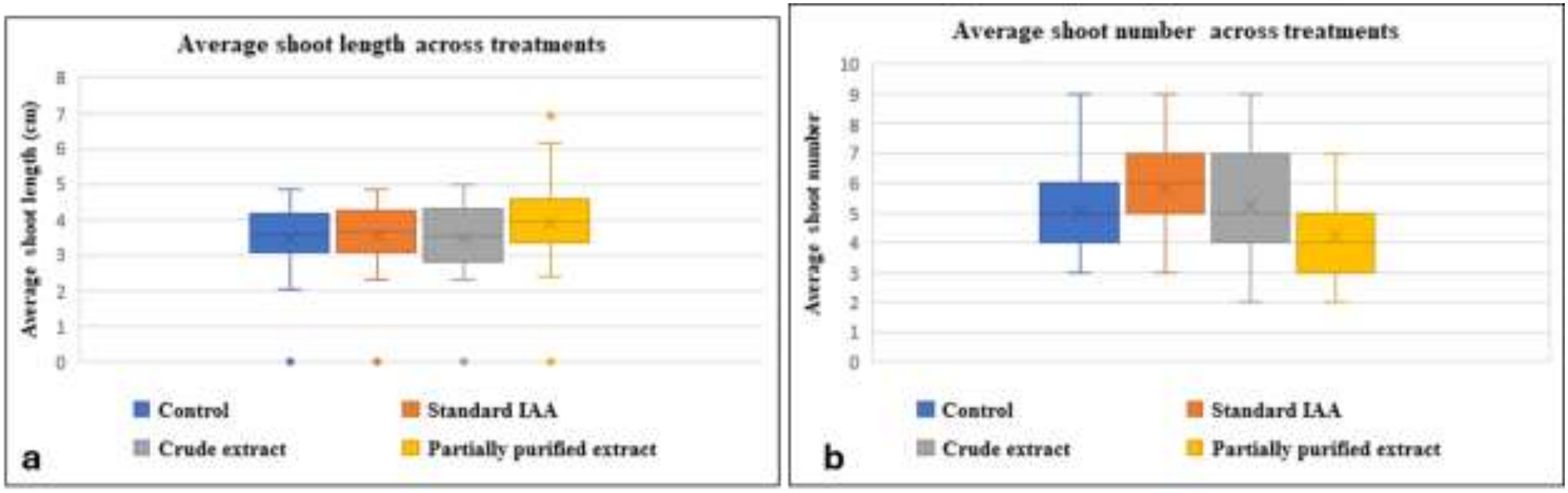
Effect of treatments on **a**: mean shoot length (cm) and :**b** mean shoot number of *O. sativa* after 45 days on half-strength MS medium.

The observation that synthetic IAA (0.5 mg/L) yielded shorter roots than the hormone-free control and induced visible leaf-tip browning toward the end of the 45-day culture period (Fig. 7) aligns with established plant tissue culture physiology, where exogenous free IAA at 0.5 mg/L can exceed the optimal endogenous auxin threshold in rice, potentially triggering ethylene-mediated inhibition of root elongation and localized oxidative stress (Ivanchenko et al. 2010; Bunsangiam et al. 2021). Notably, even though the crude fungal extract delivered an equivalent 0.5 mg/L indole dose and was incorporated prior to autoclaving, it remained biologically active, completely prevented foliar browning, and stimulated robust root elongation and green shoot development (Fig. 7).

**Fig. 7.**
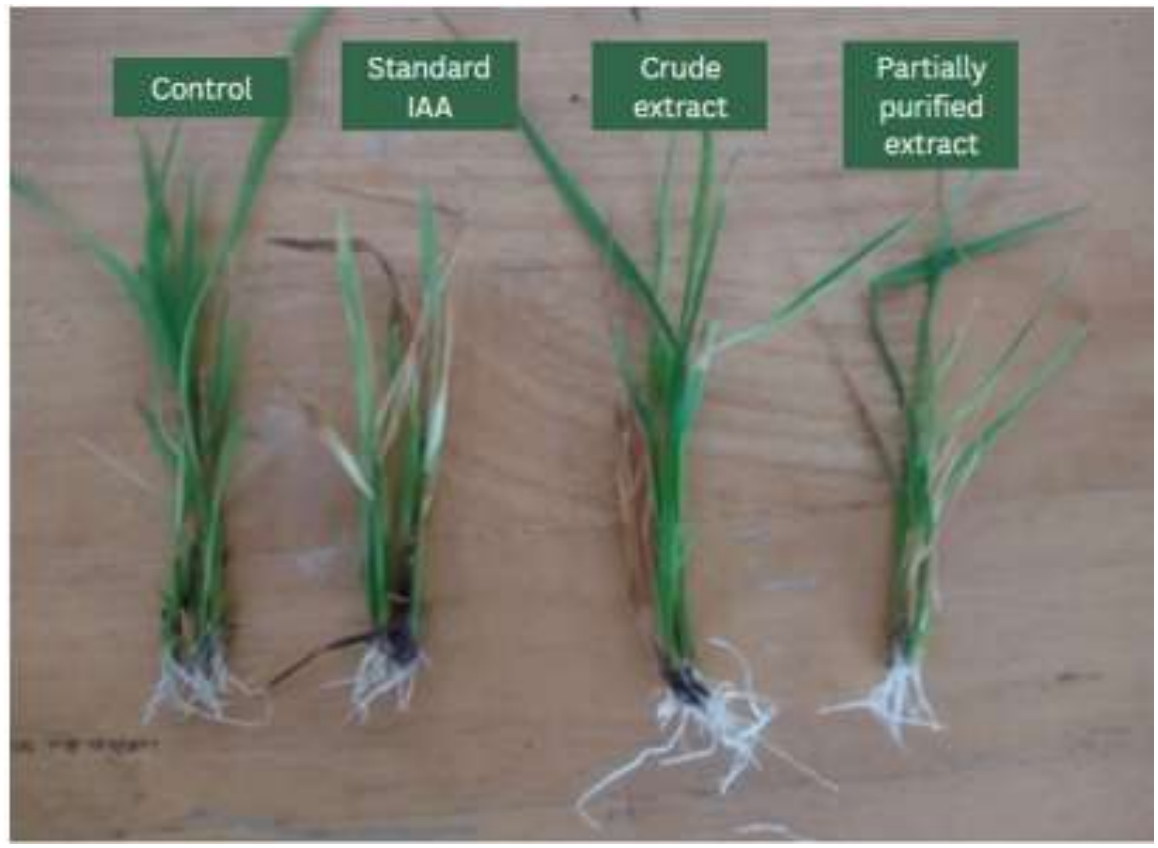
*In vitro* rooting and plantlet phenotype of *O. sativa* plantlets after 45 days on half-strength MS medium supplemented with (left to right) hormone-free control, synthetic IAA (0.5 mg/L), crude fungal extract (0.5 mg/L indole equivalents), and partially purified fungal extract (0.5 mg/L indole equivalents), illustrating enhanced root proliferation and absence of leaf browning in the crude extract treatment.

This lack of phytotoxicity reflects the evolutionary adaptation of endophytes to reside asymptomatically within living host tissues by synthesizing biocompatible metabolites that avoid triggering hypersensitive oxidative bursts (Nair and Padmavathy 2014; Jahn et al. 2021). Furthermore, the sharp decline in both root length (1.9 cm) and root number (11.04 roots/clump) following column fractionation (Fraction 4) suggests that optimal rhizogenesis likely stems from biochemical synergy between fungal IAA and co-extracted small molecule metabolites such as organic acids, phenolic antioxidants, or signaling compounds which may buffer auxin-induced reactive oxygen species (ROS) accumulation and could modulate polar auxin transport (Khalil et al. 2021; Bayubaskara et al. 2023; Singh and Kumar 2023).

Bioprospecting from a stress-tolerant host such as *Lantana camara* yielded an isolate with stable biosynthetic capacity across subcultures that achieves superior bioactivity without chromatographic fractionation. For micropropagation laboratories, utilizing unfractionated crude endophytic extract could reduce downstream purification costs while improving rooting efficiency and explant quality compared to pure synthetic IAA. Nevertheless, because the present bioassay evaluated a single standardized dose (0.5 mg/L indole equivalents) in *O. sativa* cv. IR64 over 45 days *in vitro*, future studies incorporating multi-concentration dose–response trials, LC–MS/MS structural profiling of the co-eluting metabolites, and *ex vitro* plantlet acclimatization will be essential to define the full therapeutic window and confirm transplant survival.

## Conclusion

This study demonstrates that host-compatible secondary metabolites produced by the endophytic fungus *Alternaria alstroemeriae* act as potent, non-phytotoxic growth promoters for *in vitro* rice micropropagation. Submerged fermentation with 2 mg/mL L-tryptophan maximized indole biosynthesis (0.1617 mg/mL), and multi-technique characterization (TLC, column chromatography, FTIR, and HPLC) confirmed authentic IAA alongside co-eluting fungal metabolites. When incorporated into culture media prior to autoclaving at 0.5 mg/L indole equivalents, the crude endophytic extract significantly outperformed both synthetic IAA and partially purified fungal IAA in promoting root length and root number in *Oryza sativa* L. cv. IR64 while preventing auxin-induced foliar browning. Because*A. Alstroemeriae* maintains stable biosynthetic capacity across subcultures and achieves superior bioactivity without chromatographic purification, crude extracts from host-compatible endophytes such as *A. alstroemeriae* could serve as a practical, low-cost biostimulant alternative to synthetic auxins in tissue culture media. Future metabolomic profiling (LC–MS/MS) of the co-eluting metabolites, multi-concentration dose–response trials, and *ex vitro* acclimatization studies across recalcitrant cultivars and crop species will clarify the underlying synergistic mechanisms and support broader commercial adoption

## Acknowledgements

The authors thank Azim Premji University and its faculty for institutional support and laboratory facilities. We are grateful to Dr. Aahana Ganguly for guidance in standardizing chromatography and FTIR analyses; Meera KU, Ashrith Kumar A, and Ashley Maria George for laboratory assistance; Janaki Raman K for facilitating HPLC logistics; Elizabeth Mathews and Apoorva Sriram for providing the fungal isolate; Andria D’souza and Saswata Roy for assistance with rotary evaporation and FTIR analysis; and Robust Materials Technologies Pvt. Ltd., Bengaluru, for conducting the HPLC analysis.

## Author Contributions

Bhavana Shruti Doddi, Janani Abirami Sriram, and Aabha Sujit Humnabadkar contributed to study conception, experimental execution, data collection, and initial manuscript drafting. Beena D B supervised the experimental design, data analysis, and manuscript revision. All authors read and approved the final manuscript.

## Funding

The authors declare that no external funds, grants, or other support were received during the preparation of this manuscript.

## Conflict of Interest

The authors declare no competing interests.

## Data Availability

The datasets generated and analyzed during the current study are available from the corresponding author upon reasonable request.

## Declarations

During the preparation of this manuscript, the authors used an AI language tool to improve readability and language structure, and subsequently reviewed and edited all content as needed

## Notes

### Competing Interest Statement

The authors have declared no competing interest.

### Summary of Updates

Corrections are made only in the author's affilication. Present adress and primary address both are mentioned in the manuscript now.

